# Hidden severe-response tails in single-cell perturbation atlases: a measured tail-risk dimension for perturbation consequence and CRISPR safety

**DOI:** 10.64898/2026.12.20.775628

**Authors:** Wenjie Cai, Lu Zeng, Wenjing Yang, Bing Xiao, Yumei Huang, Tingting Huang, Xinyue Yu, Guangbiao Zhou, Li Chen, Haibao Zhu

## Abstract

Assessing the functional consequence of an off-target cut remains a central and unsolved problem in sgRNA safety evaluation. Genome-wide, DNA-level assays (GUIDE-seq, CIRCLE-seq and Digenome-seq) catalog where a guide cuts; they do not say what a cut does to a cell. We test whether the subpopulation of functionally damaged cells can serve as a phenotypic safety readout for an sgRNA: shifting from the mean to the tail, rather than relying on the pseudobulk mean, which dilutes rare, severely damaged cells, we score every cell and focus on the upper tail of the severity distribution. Applying this framework to all 310,385 cells of the Replogle 2022 K562 essential screen, we identified 71 genes that meet a pre-registered hidden-risk definition. These genes exhibit benign mean profiles (n_DEG ≤ 100) yet display severe-cell fractions at least twice the control level. They are strongly enriched in spindle-assembly-checkpoint machinery (P = 4.2 × 10⁻⁶). The flagship example, PPRC1, is graded moderate by its mean profile (97 differentially expressed genes) while 65.6% of its cells are severely disrupted, and its severe-cell program (a cytosolic translation collapse with G2/M-arrest-like activation and induced mitochondrial RNA machinery) re-emerges in an independent genome-wide screen (Spearman 0.43 across 294 module effects). The severe-cell signature remains after explicit removal of cell-cycle confounds (69% of hidden-risk genes retained) and replicates in an independent cell line and in independent laboratories. We next asked what predicts tail risk. Four virtual-cell models carry little or no tail information: GEARS, scGPT (static and condition embeddings), and Lingshu-Cell (Spearman 0.07 / 0.23 / 0.01 / 0.27). In contrast, a retrieval lookup over measured perturbation signatures predicts severe-response probability accurately (held-out AUROC 0.90-0.95). Integrating sequence-level off-target scanning with this phenotypic readout, we built and released an sgRNA warning tool, which we benchmark on fifteen published sgRNAs.

## Introduction

Functional-consequence assessment has become a practical requirement of genome editing. Approved ex vivo therapies [8] and regulatory guidance on off-target analysis [9] require developers to ask, for every candidate sgRNA: if this guide cuts somewhere unintended, what would that cut do? The standard toolbox answers the where and the how often of off-target activity with genome-wide, DNA-level assays (GUIDE-seq [7], CIRCLE-seq [21] and Digenome-seq [22]), which catalog cleavage sites at nucleotide resolution, alongside sequence-level prediction tools [6]. What these approaches cannot provide is the phenotypic consequence: whether any given cut disrupts the function of a cell. The functional references available today are mean-only perturbation profiles [2,3]. The mean is the wrong statistic for this question, because safety-relevant damage concentrates in rare cells. A perturbation that drives a small fraction of cells into mitotic catastrophe or apoptosis leaves a negligible imprint on the pseudobulk mean, diluted by the unaffected majority. Average (mean) safety is not equivalent to safety; risk is carried by the tail.

The logic of this study is a chain of four claims. First, an sgRNA that mediates an edit leaves a detectable transcriptomic perturbation in the cells it acts on. Second, single-cell RNA sequencing captures that perturbation at single-cell resolution. Third, pathway scoring quantifies the functional change in each cell. Fourth, the subpopulation of cells that carry a large functional change can serve as a phenotypic safety readout for that sgRNA. We test this chain against the largest available single-cell CRISPR perturbation atlases [1–4], and we make one deliberate shift in how those data are read: from the mean, which summarizes each perturbation into a single average profile, to the tail, which asks how many cells are severely disrupted. The mean misses precisely the rare damaged cells that matter for safety; the tail is where they live. We show that the chain holds, that the tail readout is measurable, replicable and predictable by retrieval from measured atlases, and not by the gene representations of current virtual-cell models [5,10,11], which have so far failed to reproduce even the means of these atlases [13]. We integrate the readout into an sgRNA warning tool.

## Results

We test the four links of the chain in order: the first two sections establish the tail readout and defend it against confounds, the third asks what predicts it, the fourth validates it across cell lines, laboratories and modalities, and the last turns it into a tool.

### Scoring every cell reveals hidden-risk genes that the mean grades as benign

We scored all 310,385 cells of the Replogle 2022 K562 essential screen (2,058 perturbations; 10,691 non-targeting controls) by their maximum absolute pathway z-score over 230 Hallmark/KEGG modules, each module scored in control-calibrated z-units (Methods). Severe cells are those above the 99th percentile of the control distribution (score 14.13; 95th percentile 9.43; control exceedance rates 5.00%/1.00% by construction). Of 1,300 perturbations with ≥100 cells, 71 met the pre-registered hidden-risk definition: a pseudobulk n_DEG ≤ 100 (the threshold below which current frameworks grade a perturbation “moderate” or lower) yet a severe-cell fraction at least twice the control rate with binomial z ≥ 2 (Fig. 2; Table S1). We repeated the identical pipeline on the companion genome-wide screen of the same laboratory (Replogle 2022 gwps; 1,989,578 cells; 7,991 conditions with ≥100 cells). Here 142 perturbations met the hidden-risk definition, 31 of the 64 measurable essential-screen hidden-risk genes reproduced (48%), and the kinetochore/SAC enrichment intensified (outer kinetochore OR 227.5, P = 4.7 × 10⁻⁷; dynein recruitment to the kinetochore OR 16.8, P = 3.4 × 10⁻⁵; Table S1). The mean-weak/tail-heavy structure is thus not a property of one screen but a genome-wide, reproducible architecture.

The flagship case is PPRC1: its mean profile records 97 differentially expressed genes, placing it in the “moderate” tier of existing frameworks; its tail profile shows that 65.6% of its cells exceed the severe-state threshold (tail strength 15.9). The mean therefore obscures a population in which nearly two-thirds of cells are severely disrupted. Dissecting PPRC1-internal contrasts (severe versus non-severe cells of the same perturbation, n = 80 versus 42), the severe cells show a coherent damage program. Cytosolic translation initiation collapses (module Cohen’s d = −2.67, P = 2.2 × 10⁻¹⁹), with ribosomal-protein transcripts uniformly down (RPL10/11/12, RPS8/19/27, EEF1A1) and RNA-binding proteins and mitochondrial RNA machinery up (HNRNPA2B1, SFPQ, LRPPRC, a functional partner of PPRC1, and the mitochondrial transcript MT-ND5). Cell-cycle modules rise in the severe cells (G2M d = +0.47, P = 0.034; E2F d = +0.63, P = 0.009), a G2/M-arrest-like state opposite to the global low-cycle association of severity. GSEA over the gene-level effect ranks enriches translation initiation, MYC targets, p53 pathway, G2M, mitotic spindle and DNA repair sets (Fig. 1c; Supplementary S9). In the independent genome-wide screen, PPRC1 again reached 56.1% severe cells (n = 262), and its module-level severe-versus-non-severe effect profile correlated across screens at Spearman 0.43 over 294 shared modules (P = 1.7 × 10⁻¹⁴; Fig. 1d). The flagship damage program is a reproducible molecular entity, not a sampling artifact. Hidden-risk genes are strongly enriched in mitotic spindle-assembly-checkpoint (SAC) and kinetochore machinery (HALLMARK_MITOTIC_SPINDLE, P = 4.2 × 10⁻⁶, odds ratio 8.6, 10 of 33 genes; spindle-assembly-checkpoint signaling, cohesin dissociation in anaphase, CENPE-NDC80 interaction, outer kinetochore organization, kinetochore dynein recruitment, all P < 0.005; Fig. 2d), together with COPI vesicle formation (P = 4.9 × 10⁻⁴) and ribosome biogenesis (POP4, ESF1, TSR1, DDX10, RRP9 among the top hits). This pattern is mechanistically coherent. SAC perturbations are buffered by checkpoints in most cells, leaving the mean largely unchanged, while a minority of cells undergo catastrophic mitotic failure. Tail rate was negatively associated with knockdown depth (|self-knockdown log2FC| versus tail rate, Spearman −0.20, P = 2.2 × 10⁻¹², n = 1,160), implying that tails are not a monotone function of perturbation dose but instead reflect incomplete or mosaic knockdown or low-abundance targets.

**Fig. 1.**
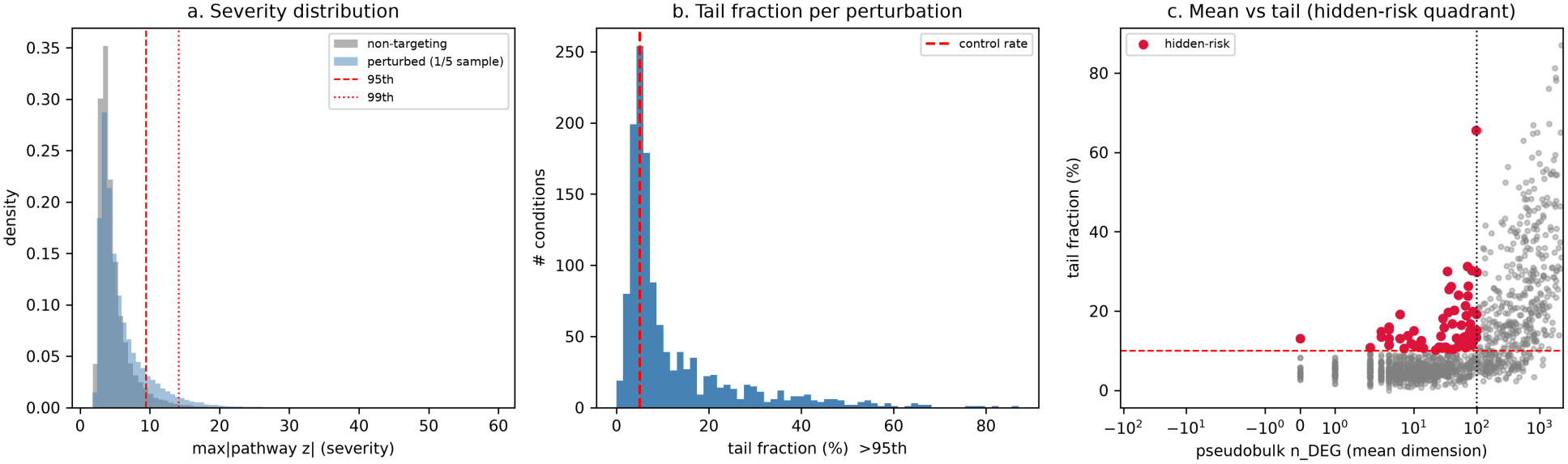
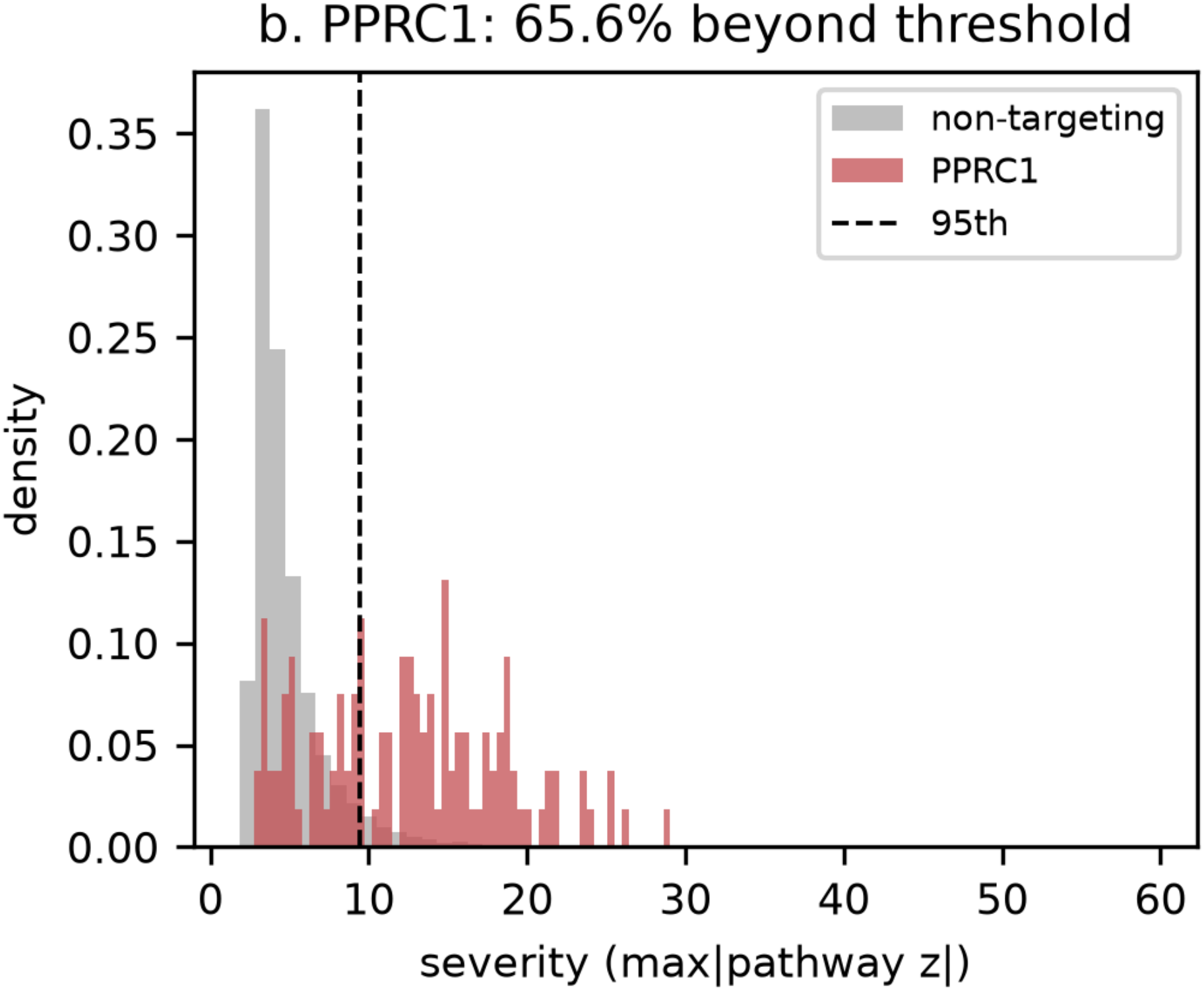
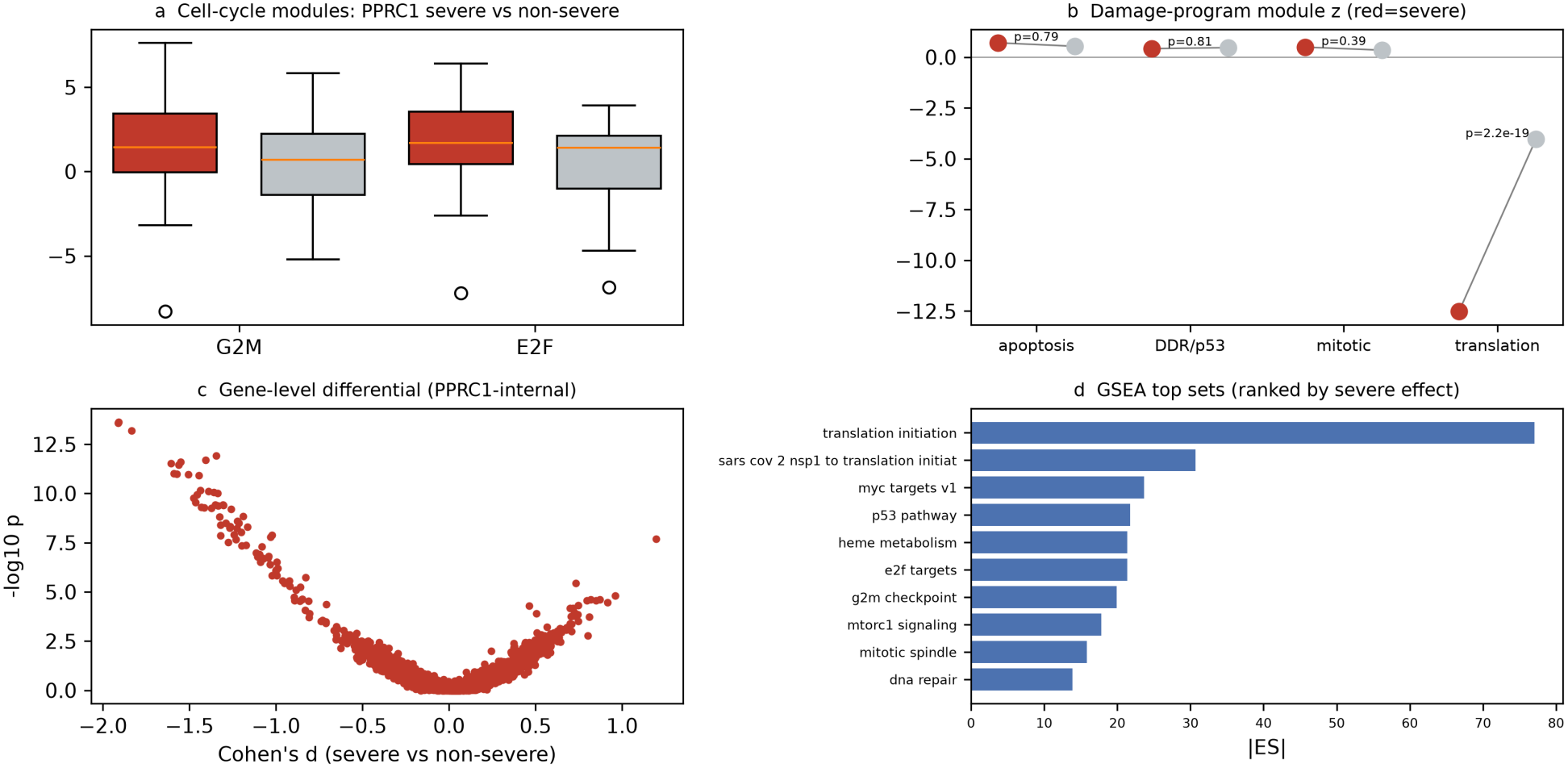
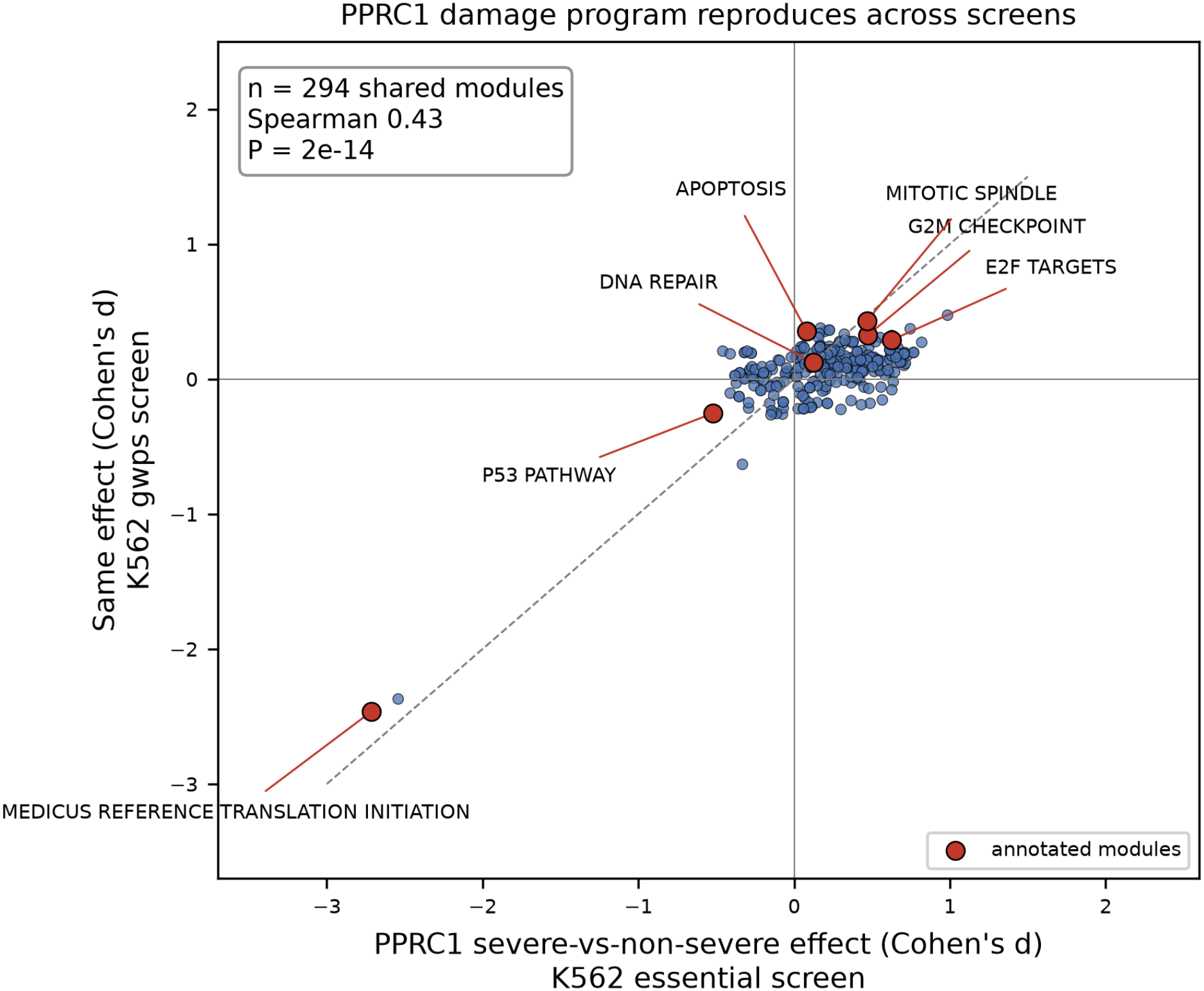
The tail-risk paradigm. a, severity-score distribution of controls (thresholds) versus perturbations; b, PPRC1: mean position versus cell-level distribution (65.6% beyond threshold); c, PPRC1-internal severe-versus-non-severe program: cell-cycle modules, damage-group scores, gene-level volcano, GSEA top sets; d, cross-screen reproduction of the PPRC1 module-effect profile (essential versus gwps, Spearman 0.43, n = 294).

**Fig. 2.** Hidden-risk atlas. a, mean × tail scatter for 1,300 perturbations (hidden quadrant); b, tail-fraction histogram; c, top hidden-risk genes with tail rates; d, enrichment (mitotic spindle/SAC, OR 8.6).

### The severe-cell signature survives cell-cycle confound removal

Because our severity score is a deviation score, extremes of cell-cycle phase can masquerade as damage. In the primary data, severity correlated negatively with cycling programs among controls (max|z| × G2M r = −0.20; × E2F r = −0.33), and severe cells occupied low-cycle states (median G2M score −3.8 versus −0.2 overall). We regressed the severity score on second-order polynomials of G2M/E2F module scores and recomputed all thresholds (95/99: 3.13/7.23), tail rates, and the hidden-risk list on the residuals. The core findings survive: 49 of 71 hidden-risk genes (69%) remain, including the SAC/kinetochore core (CDC20/CDC23/CDC27 of the APC/C, CLSPN, DYNC1H1/DYNC1I2) and ribosome-biogenesis hits (Table S2). The adjusted severe-state signature is purer: severe cells shut down translation initiation (Cohen’s d = −2.80), MYC targets (−1.26), glycolysis and oxidative phosphorylation, and activate apoptosis (d = +1.08), TGF-β, UV-response and stress axes (Fig. 3; correlation with the unadjusted signature r = 0.84). Severe cells are not merely a cycling phase; they occupy a recognizable growth-shutdown-plus-stress state shared across perturbations. As a sensitivity analysis, restricting the hidden-risk screen to cycling-phase strata shows that the signal concentrates in low-cycle cells (26 hidden-risk genes retained in the G2M-low stratum, 25% overlap with the full list) and largely vanishes among high-cycle cells (8 genes, 7% overlap), consistent with a quiescence-arrest phenomenon rather than a cycling artifact.

**Fig. 3.** Confound defense. a, control max|z| versus G2M/E2F; b, severe-cell cycle-phase positions; c, adjusted versus unadjusted hidden-risk overlap (49/71); d, Papalexi mirror signature and its cycle-composition explanation.

**Fig. 4.**
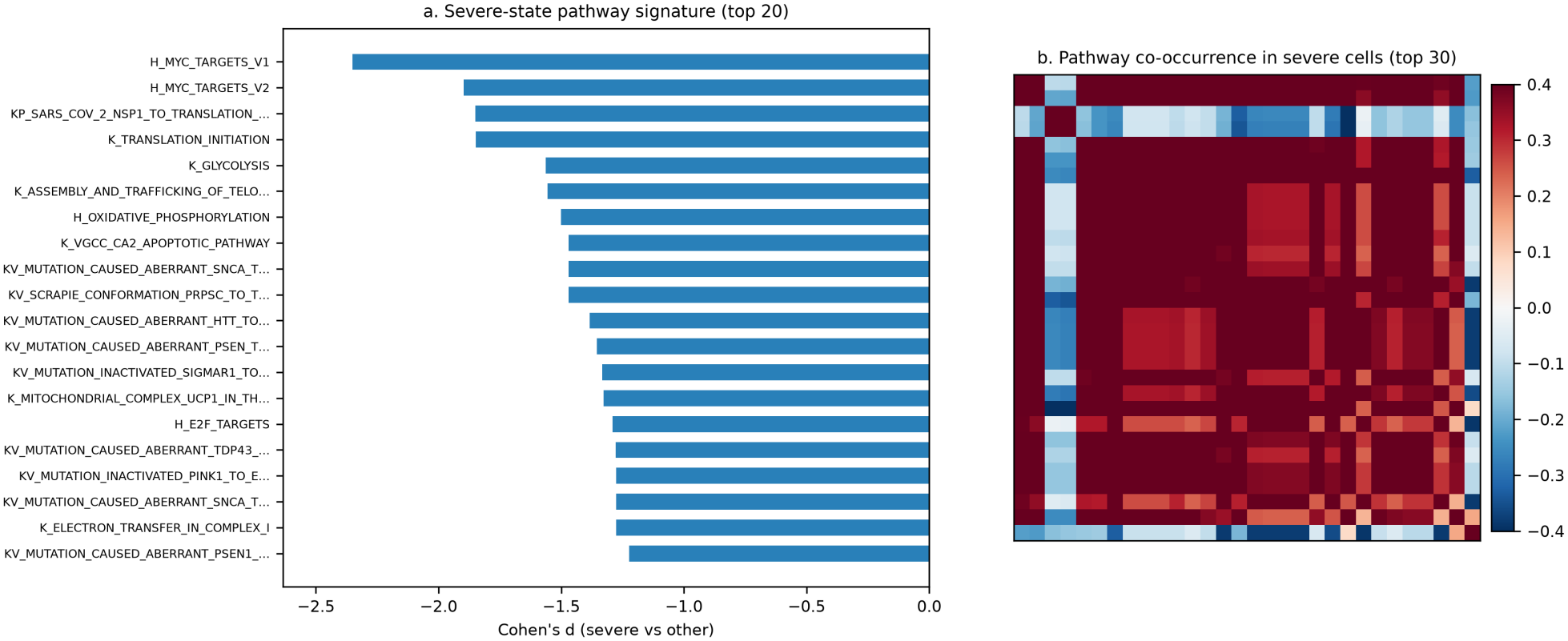
Severe-state signature. K562 adjusted signature (translation shutdown, apoptosis/stress up) and its stability (r = 0.84).

### What predicts tail risk: retrieval from measured atlases, not virtual-cell models

Can severe-response probability be predicted for perturbations that lack measured single-cell data, the situation of a novel off-target gene? Under an identical 5-fold gene-split protocol we compared the global tail-mean baseline, 5-nearest-neighbor retrieval over measured perturbation signatures, a GO-graph GNN with a tail head (quantile loss, τ = 0.5/0.9) augmented with the retrieval feature, and static or condition-aware gene representations of four virtual-cell models (GEARS trained embeddings [10], scGPT static and condition embeddings [11], and Lingshu-Cell ESM2-derived gene embeddings [16]). Retrieval transfer predicted tail rate with held-out Spearman 0.71 and hidden-risk AUROC 0.90; the GNN tail head improved this to 0.74/0.95 (RMSE 0.065 versus 0.120 for retrieval alone and 0.129 for the global mean; Fig. 5). The four pretrained representations carried little or no tail information alone (Spearman/AUROC: GEARS 0.07/0.54; scGPT static 0.23/0.65; scGPT condition 0.01/0.49; Lingshu 0.27/0.68), and adding them to signature-plus-retrieval features never exceeded the GNN arm (0.73-0.75/0.94-0.95). Virtual-cell models thus fail this task twice over: their simulated means do not match measured means [13], and their gene representations do not carry tail information. A simple lookup over real, measured perturbations succeeds. The increment over retrieval comes from the light GO-graph structure, not from pretrained knowledge: the effective engine for rare severe responses is empirical-atlas retrieval (Fig. 5b).

**Fig. 5.**
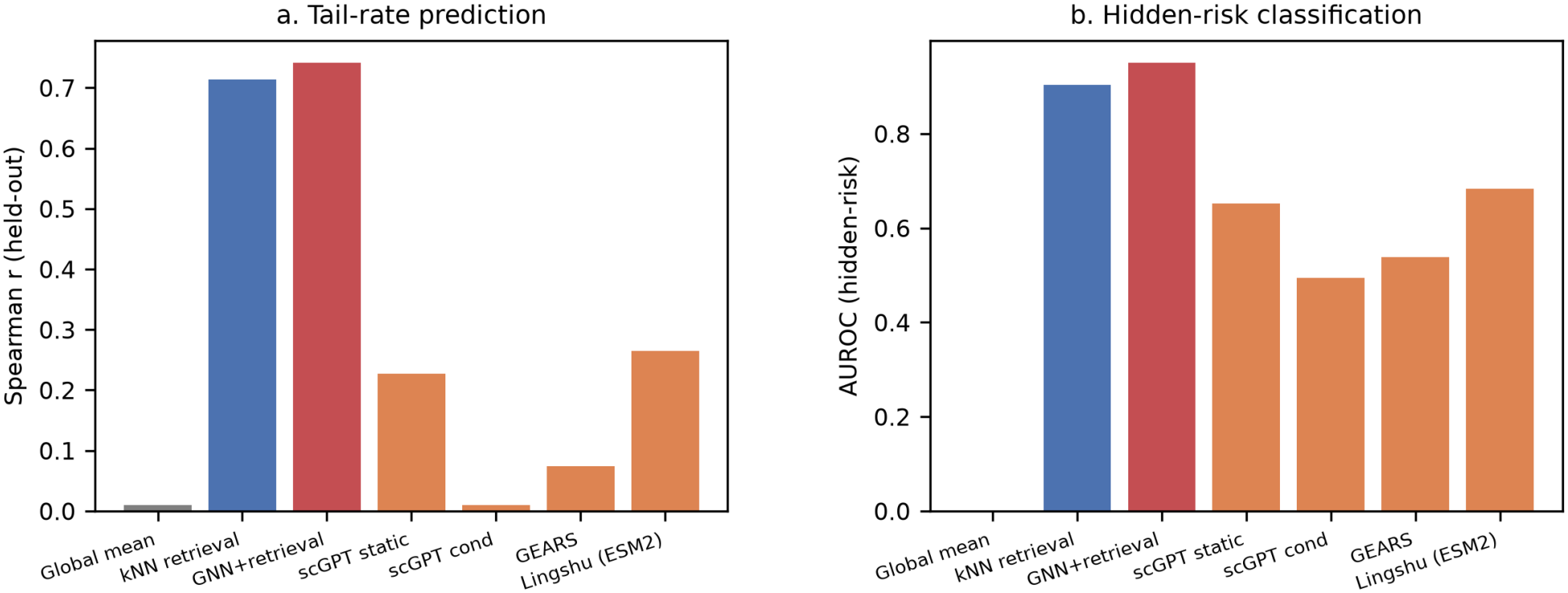
Prediction. a, retrieval versus baselines versus GNN (RMSE/Spearman/AUROC); b, four pretrained representations versus retrieval (bar chart); c, AUROC curves.

### Cross-dataset validation: the phenomenon replicates; gene-level transfer is partial

We repeated the analysis in a second cell line and in several independent laboratories. In the Replogle 2022 RPE1 essential screen (162,733 cells), 426 perturbations passed the power threshold and 9 met the hidden-risk definition (TADA2A 17.1%, PET117 14.3%, TUT1 13.5% tail rates; Table S3). The mean-weak/tail-heavy structure replicates in an independent cell line. Gene-level overlap with K562 was, however, limited to PRMT5 (1 of 9), indicating that which gene is tail-risky depends partly on cellular context; we therefore attach L1/L2 evidence grades to profiles. In an independent laboratory and platform, the Papalexi 2021 eccite-seq K562 screen (20,729 cells; 26 perturbations), the tail structure again appeared (SMAD4 14.3%, MYC 12.8%, STAT1 12.4% versus 5.0% control), while the raw severe-state signature was the mirror image of the K562 signature (E2F targets d = +1.88; G2M +1.81, versus −0.91/−0.71 in the primary screen). In this IFN-γ-stimulated system the most deviant cells are the actively cycling minority, exactly the cycle-composition confound described in the cell-cycle analysis above, and the signature resolves as a composition effect (Fig. 3d). In the Adamson 2016 CRISPRi screen [14], processed from the harmonized scPerturb matrices [2] (10X010 growth panel; 65,337 cells; 98 gene conditions with n ≥ 30), the tail structure appeared in a further independent laboratory and chemistry. Twelve conditions exceeded 1.5× the control severe-cell rate, dominated by the unfolded-protein-response machinery (ATF4 63.1%, n = 325; XBP1 64.7%; IRE1 58.1%; PERK 29.1%; PSMD12 30.6%) and aminoacyl-tRNA synthetases (CARS 13.6%, SARS 11.8%, QARS 10.6%, HARS 8.9%), the same functional classes that dominate the K562 primary atlas. Across the 34 genes measured in both K562 screens, gene-level tail rates transferred across laboratories within the same cell line (Spearman 0.60, P = 1.7 × 10⁻⁴; Fig. S1). Transfer across cell lines (K562 to RPE1, 16 shared genes, Spearman −0.10, not significant) and across systems (K562 to the Frangieh melanoma screen, not significant; below) did not. This same-line/lab-robust, cross-line/context-dependent pattern is laid out in a 20-gene validation matrix across five datasets (Table S8). Two further panels served as specificity controls: the Adamson 10X005 UPR panel (7 conditions, 15,006 cells) and the Dixit 2016 Perturb-Seq transcription-factor panel [1] (10 conditions, 51,898 cells) showed no condition above 1.5× control. Tail risk is gene-specific, not a generic consequence of perturbation. Norman 2019 (103 conditions) was underpowered and is reported transparently without interpretation. Finally, in a Cas9 mosaic system (the Frangieh 2021 Perturb-CITE-seq screen of patient melanoma models; SCP1064; 218,331 cells; 248 targeted genes; 15,621 no-site control-guide cells) [18], we asked whether cutting itself produces severe states. Within each condition, edited cells of specific genes carried substantially higher severe-cell fractions than same-condition control-guide cells (e.g., MYC 13.4% versus 4.2%, ratio 3.2; DNMT1 13.2% versus 4.2%; PABPC1 14.9% versus 5.1%), while most genes showed no excess, a gene-specific, causality-consistent mosaic signal whose severe genes (HASPIN, NOLC1, TOP1MT) echo the K562 hidden-risk machinery. Gene-level tail rates did not, however, transfer between systems (15 bridge genes, Spearman −0.09, P = 0.75, not significant; underpowered and reported transparently), reinforcing the cell-context dependence of which genes are tail-risky and the L1/L2 grading we adopt. A K562-trained retrieval predictor transferred to RPE1 retains positive but attenuated accuracy (n = 308 genes with shared signatures; Spearman 0.40, hidden-risk AUROC 0.70, versus 0.71/0.90 within K562), defining the expected cross-cell-line decay that motivates evidence grading and cell-type-matched references.

### An sgRNA warning tool integrating sequence, mean and tail evidence

We joined the phenotypic readout with sequence-level off-target prediction: an input sgRNA spacer is scanned genome-wide (≤5 mismatches, strict NGG, both strands), off-target sites are mapped to genes via GENCODE annotations (coding/exon/UTR/promoter/intronic/intergenic), and each gene receives its mean consequence (n_DEG) and its tail profile (measured, or retrieval/GNN-predicted) together with a warning tier. The scan supplies the DNA-level layer; the profiles supply the phenotypic layer that DNA-level assays do not. For the Fu-2013 VEGFA site-3 sgRNA, the dominant off-target (MAX; 2 mismatches; 8.9% measured editing [12]) carries 707 differentially expressed genes in its mean profile and a measured severe-cell fraction of 35.6% (n = 180). Mean-severe and tail-heavy at once, the site is flagged with the highest warning tier (Fig. 6; Table S4). By contrast, the null-reference gene BCAR1 (0 DEG) shows a 4.5% tail rate, indistinguishable from the control level, and DNM1 (0 DEG) 2.7%. To benchmark the tool against independent experimental ground truth, we assembled a panel of fifteen published sgRNAs spanning four evidence classes. The first is clinically deployed guides with deep off-target profiling, represented by the Casgevy BCL11A erythroid-enhancer spacer, for which no off-target editing was detected among 223 candidate sites sequenced to 15,188-fold coverage in CD34+ HSPCs [8]. The second is guides with well-characterized off-target sites (VEGFA sites 1-3, EMX1, HEK site 4, HEK293_sgRNA1-3; GUIDE-seq site counts from [7] Table S4). The third is guides with measured off-target consequences: VEGFA site 1, with validated off-target mutation rates of 25.7%, 9.2% and 17.1% [12], and the allele-specific EYS exon-34 guide, whose on-target cleavage produced microhomology-mediated end joining, unrepaired breaks and loss of chromosome 6 arms or the entire chromosome in human embryos [20]. The fourth is truncated 18-nt guides, whose off-target cleavage is reduced up to 5,000-fold [19]. Experimental labels were fixed from the literature before any prediction was computed. The sequence dimension ranked VEGFA site 3 (412 sites ≤3 mismatches) and HEK site 4 (104) highest, and the functional dimensions (mean and tail hits among ≤3-mismatch sites) flagged VEGFA site 3 and HEK site 4 as moderate-to-high. The clinically safe BCL11A, RNF2 and FANCF spacers received no mean or tail warnings. This is consistent with the fact that the highest-frequency VEGFA-T1/T2 off-target mutations fall in non-genic sequence (cutting without functional consequence), and with the known boundary that sequence similarity over-predicts for truncated guides, matching their experimentally reduced cleavage (Table S4; Fig. 6).

**Fig. 6.**
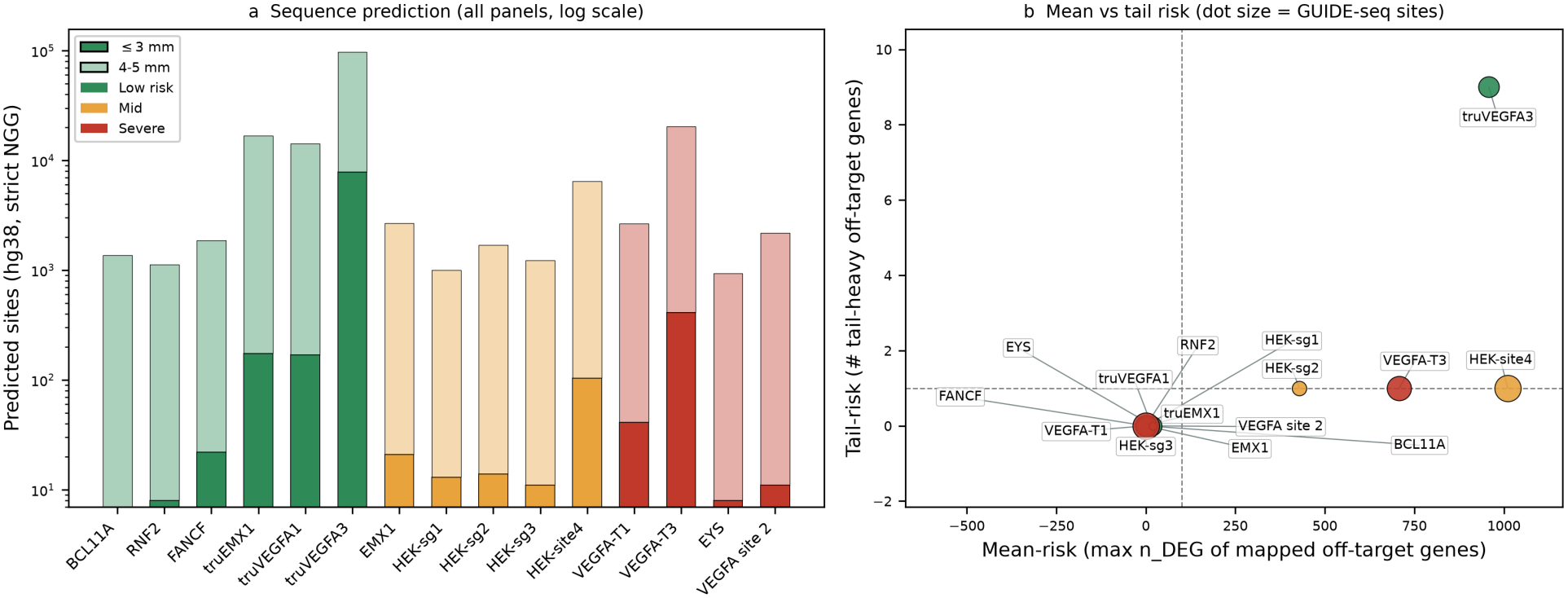
Fifteen-sgRNA benchmark. a, predicted off-target sites per published sgRNA (≤3 versus 4-5 mismatches, log scale; colors = literature-fixed experimental classes: low-risk green, mid orange, severe red); b, mean-risk (max n_DEG) versus tail-risk (tail-heavy gene count) among ≤3-mismatch sites, dot size = GUIDE-seq off-target count.

### The TailRisk-Atlas

All measurements, lists, signatures and replication tables are released as a dual-track atlas (tail_atlas.csv; one row per gene: mean-dimension n_DEG, severe-cell fractions rate95/99, tail strength, mean damage-pathway count, power tier, hidden-risk flag; Table S1; Fig. 7), distributed as downloadable tables at Zenodo, DOI 10.5281/zenodo.25455801, accompanied by the query service and the warning-report tool (markdown/JSON output), with all pipeline scripts released on GitHub. The atlas is a risk-ranking and mechanistic resource, not a regulatory safety conclusion.

**Fig. 7.**
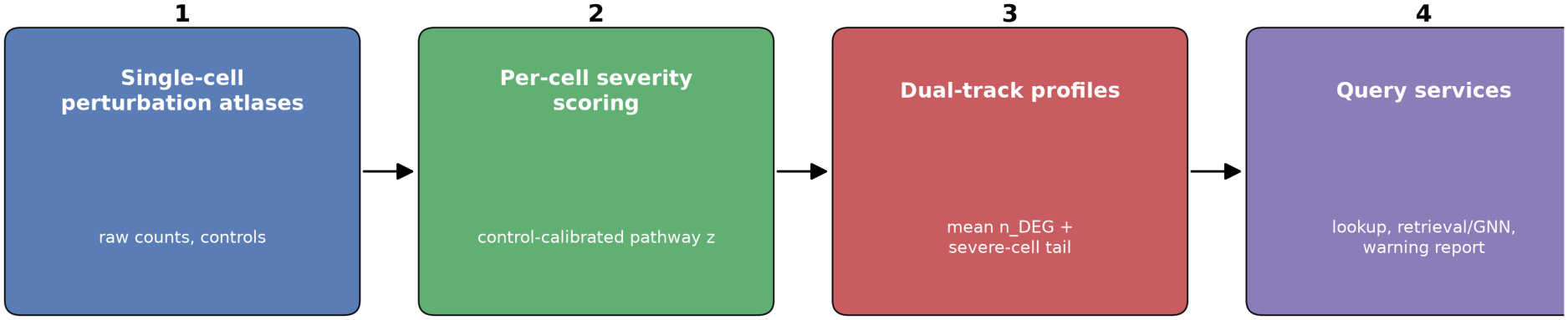
The TailRisk-Atlas: four layers from raw data to query services (data → scoring → profile → service). Evidence grades L1 (measured) / L2 (cross-line reference) / L3 (retrieval-predicted) / L4 (unavailable) are defined in Methods.

## Discussion

Single-cell perturbation atlases contain a hidden layer, the severe-response tail, that the mean systematically obscures. Read back through the chain of claims, the evidence lines up link by link. Editing leaves a detectable transcriptomic perturbation: in the Cas9 mosaic screen, edited cells of specific genes carried higher severe-cell fractions than control-guide cells of the same condition, while most genes showed no excess. Single-cell scoring captures that perturbation where the pseudobulk mean cannot: 71 hidden-risk genes, including the flagship PPRC1 with a two-thirds-severe population, would be graded moderate or benign by their means. Pathway scoring quantifies it into a coherent state, a growth-shutdown-plus-stress program enriched in SAC/kinetochore machinery. And the damaged subpopulation behaves as a safety readout: it replicates across cell lines and laboratories, it tracks known-dangerous sgRNAs such as the VEGFA site-3 MAX case and the EYS chromosome-loss guide, and it is predictable by retrieval from measured atlases but not by the gene representations of pretrained generative models.

The identification of SAC/kinetochore machinery as the dominant hidden-risk category is mechanistically plausible and actionable. These are precisely the perturbations whose population mean stays benign while a minority of cells suffer mitotic catastrophe, and they are common off-target classes of cell-cycle and replication genes.

The negative dose-response association cautions against interpreting tail risk as a simple function of perturbation strength. Mosaic or incomplete knockdown may itself generate tails, a hypothesis testable in guide-level analyses of the same data.

Four pretrained model families (spanning GNN, foundation-transformer, and world-model designs) carried little or no tail information, whereas a simple 5-nearest-neighbor lookup over measured signatures achieved an AUROC of 0.90. This result is consistent with the broader evidence that generative perturbation models do not yet encode perturbation-outcome knowledge [13], and reframes the practical question from “which model simulates the cell” to “which measured neighbors carry the answer”. The same holds for distribution-level adjustments. A tail-weighted, stochastic variant of the CellOT transport map (Methods), trained and evaluated under the pre-registered protocol on five genes, underestimated severe-cell fractions by one to two orders of magnitude (Spearman 0.56 and 0.10 in two hyperparameter regimes; mode collapse in the second). This is consistent with the structural limitation that transport maps cannot generate cell states outside the control manifold.

Limitations. Per-condition power is modest (median ∼150 cells), so single-gene tail rates are noisy and the hidden-risk list should be read with its binomial confidence; we stratified by power throughout. The primary atlas is K562-centric; gene-level transfer was robust only within the same cell line across laboratories (K562 and Adamson, Spearman 0.60) and partial or absent across cell lines and systems, and we therefore attach L1/L2 evidence grades and recommend cell-type-matched references where available. The severity score is transcriptomic; prospective functional validation (flow-cytometric apoptosis/arrest readouts for representative hidden-risk genes) is planned. CRISPRi modality boundaries apply. Tail risk is a ranking and mechanism lead, not a regulatory safety conclusion.

In summary, average (mean) safety is not equivalent to safety. DNA-level assays report where a guide cuts; tail statistics report what the cut does. The latter give perturbation consequence a second, distributional dimension, one that is measured, replicable, and predictable by retrieval. They turn rare severe responses into a first-class, queryable object of CRISPR safety assessment: a phenotypic safety readout alongside the DNA-level one.

## Methods

### Data

Primary: scperturb_gene_ReplogleWeissman2022_K562_essential.h5ad (310,385 cells × 8,563 genes; raw UMI counts; MD5 d8cba17576d1a8afc0f7d71b79cad0f7, matching the official record [2]). Genome-wide replication: ReplogleWeissman2022_K562_gwps.h5ad (1,989,578 cells × 8,248 genes; MD5 13db594f8f1d2ccb88fec44a13e414dc, matching the official record; controls: 75,328 non-targeting cells; conditions with ≥100 cells: 7,991). Further replication: Replogle 2022 RPE1 essential (162,733 cells; processed log1p matrix); Papalexi 2021 eccite-seq (GSE153056; 20,729 cells; perturbation assignment by dominant guide count; NT controls n = 2,386); Norman 2019 (91,205 cells); Adamson 2016 harmonized h5ads [2] (10X010 growth 65,337 cells, 10X005 UPR 15,006 cells; controls: negative-control guides 62(mod)/63(mod)/Gal4-4(mod)); Dixit 2016 harmonized h5ad [2] (51,898 cells; controls: INTERGENIC single-guide cells; double-guide and unassigned cells excluded); conditions with <30 cells excluded from interpretation.

### Per-cell severity scoring

log1p(CP10K) normalization; per-gene z-scores against the mean/sd of the 10,691 non-targeting control cells; module scores = mean member-gene z × √n over 230 Hallmark (50) and KEGG-medicus (∼180) sets with ≥10 data genes (the decoupler z-score method, implemented in-house); severity S = max|module z|. An early dimension-mismatch version (control statistics computed on raw counts, scoring in log space) produced a degenerate control threshold (95th ≈ 99th percentile) and was corrected; all reported numbers use the corrected pipeline. Control thresholds: 95/99 percentiles of S (9.434/14.125).

### Tail statistics and hidden-risk definition (pre-registered)

Tail rate = fraction of cells with S above the 95th-percentile control threshold; tail strength = median S of tail cells; damage-pathway count = number of modules with |z| > 3. Analyzable: ≥100 cells (n = 1,300); ≥500 cells flagged main tier. Hidden risk: n_DEG ≤ 100 (mean-dimension differentially expressed gene count from our reference library of measured perturbation profiles, released with the atlas) AND tail rate ≥ 2× control rate AND binomial z ≥ 2. Enrichment: one-sided Fisher exact against Hallmark/KEGG sets, background = 1,300 analyzed genes.

### Cell-cycle confound removal

G2M/E2F module scores were regressed out of S by a global second-order polynomial (including interaction); thresholds, tail rates and the hidden-risk list were recomputed on residuals (adjusted thresholds 3.128/7.226).

### Cross-dataset analyses

Identical pipeline per dataset with its own control cells and thresholds; RPE1 mean profiles from our reference library (L2); Papalexi perturbation assignment by per-cell dominant guide; signature migration = Pearson correlation of the dataset’s severe-vs-other Cohen’s d vector with the K562 signature over shared pathways.

### Prediction protocol

Labels: rate95 for 1,296 signature-covered conditions; features: top-500-|LFC| normalized perturbation signatures. 5-fold gene split (seed 42). Baselines: global tail mean; 5-NN retrieval (train-only neighbors). GNN: two-layer message passing over a GO-term-sharing graph (edge if ≥2 shared terms, weight = overlap/min), head on [graph latent ⊕ raw features], quantile loss τ = 0.5/0.9, 400 epochs, inductive folds (test-test edges removed); a deployment model was retrained on all data for the released service (CV figures reported). Pretrained representations: GEARS trained gene-embedding table from our own training runs; scGPT-human checkpoint (perturblab/scgpt-human; sha256 6cb5d451…, verified) static embeddings (encoder.embedding.weight) and condition embeddings (hand-written key-exact loader; forward over [<cls>, GENE]; CLS⊕gene concatenation); Lingshu-Cell official gene_embeddings.npz (18,036 genes × 5,120, ESM2-derived). All representations were tested alone, with the retrieval feature, and with signature-plus-retrieval, under the identical split and head.

### Frangieh 2021 mosaic analysis

SCP1064 processed data (RNA_expression.csv.gz, RNA_metadata.csv); per-cell sgRNA assignment from metadata (targeting GENE_#; no-site control guides NO_SITE/ONE_NON-GENE_SITE); identical scoring pipeline with control-guide calibration; within-condition edited-vs-control-guide tail comparison and cross-system bridge-gene correlation as described.

### Adamson 2016 and Dixit 2016 (harmonized matrices)

We used the scPerturb harmonized h5ad files (Zenodo record 7041849) for AdamsonWeissman2016_GSM2406681_10X010 (growth panel; 65,337 cells), GSM2406677_10X005 (UPR panel; 15,006 cells) and DixitRegev2016 (51,898 cells); all files were MD5-verified against the record checksums, which also resolved the gene-name mapping of the original matrices. The identical scoring pipeline (log1p(CP10K), control mean/sd in log space, 230-module control-calibrated z, control 95/99 percentile thresholds) was applied with dataset-matched controls (Adamson: negative-control guides 62(mod)/63(mod)/Gal4-4(mod); Dixit: INTERGENIC single-guide cells, excluding double-guide cells and unassigned barcodes); conditions with fewer than 30 cells were excluded from interpretation.

### Adjusted CellOT experiment

A tail-weighted, stochastic variant of the CellOT transport map (ICNN Monge map with quantile-weighted MMD loss, identity regularization, and a learned per-cell covariance head for repeat sampling) was trained per gene on 2,400 control cells versus 122-246 perturbed cells for five genes (PPRC1, NDC80, BCAR1, DNM1, PCNA) and evaluated against measured tail rates under the pre-registered protocol; hyperparameters followed two pre-registered regimes (Results).

### Warning report

Off-target scan: s42 pipeline (≤5 mismatches, strict NGG, both strands, hg38 no-alt). Gene mapping: GENCODE v47 basic GTF (coding/exon/UTR/promoter±2 kb/intronic/intergenic). Tail service: measured > GNN > kNN > unavailable, with tier thresholds (high: rate95 ≥ 10% or hidden-risk; medium 5-10%; low ≤5%). Report: markdown + JSON.

### Fifteen-sgRNA benchmark

Panel spacers were taken verbatim from the publications (Fu 2013 [12], Fu 2014 [19], Tsai 2015 Table S4 [7], Frangoul 2021 [8], Zuccaro 2020 [20]); experimental labels (low-risk / identified off-targets / measured consequences) were fixed from the literature before running the tool, and GUIDE-seq site counts were computed from Tsai 2015 Table S4 rows re-mapped to hg38. Prediction columns: sequence = sites ≤3 mismatches; mean-risk = ≤3-mismatch sites whose mapped gene has n_DEG ≥ 100; tail-risk = ≤3-mismatch sites whose mapped gene carries a tail-high tier. Known boundaries are reported: truncated 18-nt guides are scored under full-length energetics (sequence similarity over-predicts relative to their measured cleavage reduction [19]); the EYS guide is allele-specific, and its on-target site is absent from the WT reference by design.

## Code and data availability

Atlas tables, query service, warning-report tool and pipeline scripts are released at https://github.com/haibaozhu2-coder/tailrisk-cell; the raw single-cell data are available from refs. 2,3 and GEO.

## Acknowledgements

This work was supported by the Quanzhou Science and Technology Program Project (2025QZC02DW) and the Scientific Research Project of the General Administration of Customs of China (2025HK012, 2025HK040).

## Supplementary

S1 tail_atlas.csv (1,300 dual-track profiles, plus the gwps extension with 7,991 conditions); S2 cycle-adjusted hidden-risk list; S3 RPE1/Norman/Papalexi tables; S4 15-sgRNA benchmark table and warning reports; S5 dose-response; S6 full enrichment table; S7 methods details (all scripts); S8 20-gene five-dataset validation matrix; S9 PPRC1 deep-dive tables (module d profile, gene-level volcano, GSEA, gwps cross-screen validation); (All entries verified against PubMed esummary records; bracketed numbers in the text follow this order.)

---

**Fig. S1.**
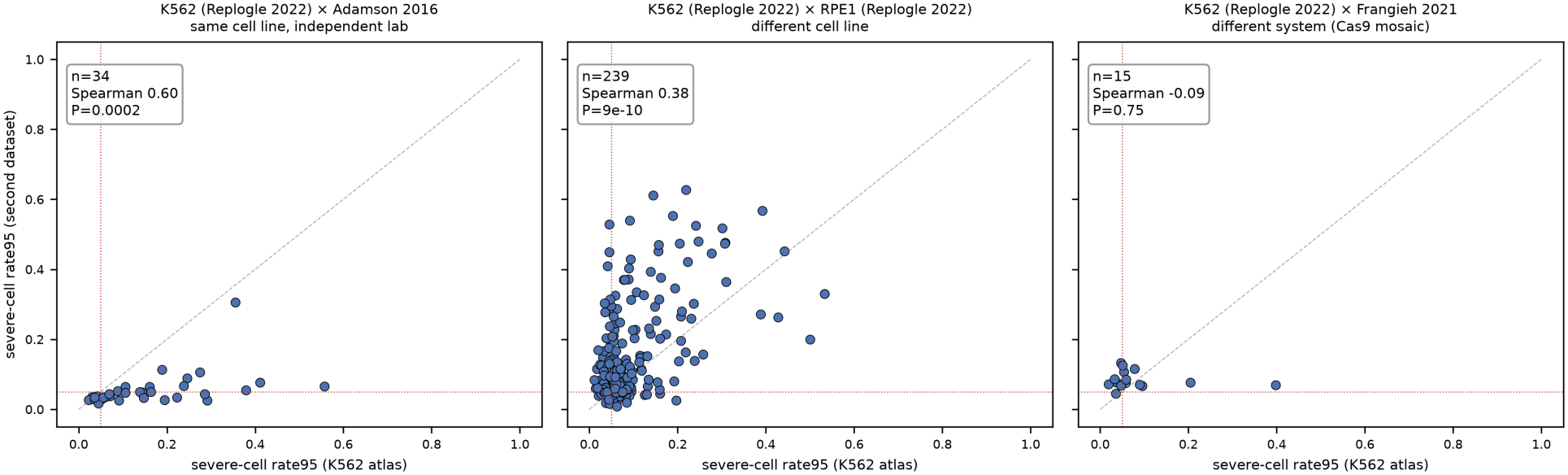
external transfer scatters (K562×Adamson / K562×RPE1 / K562×Frangieh);

**Fig. S2.**
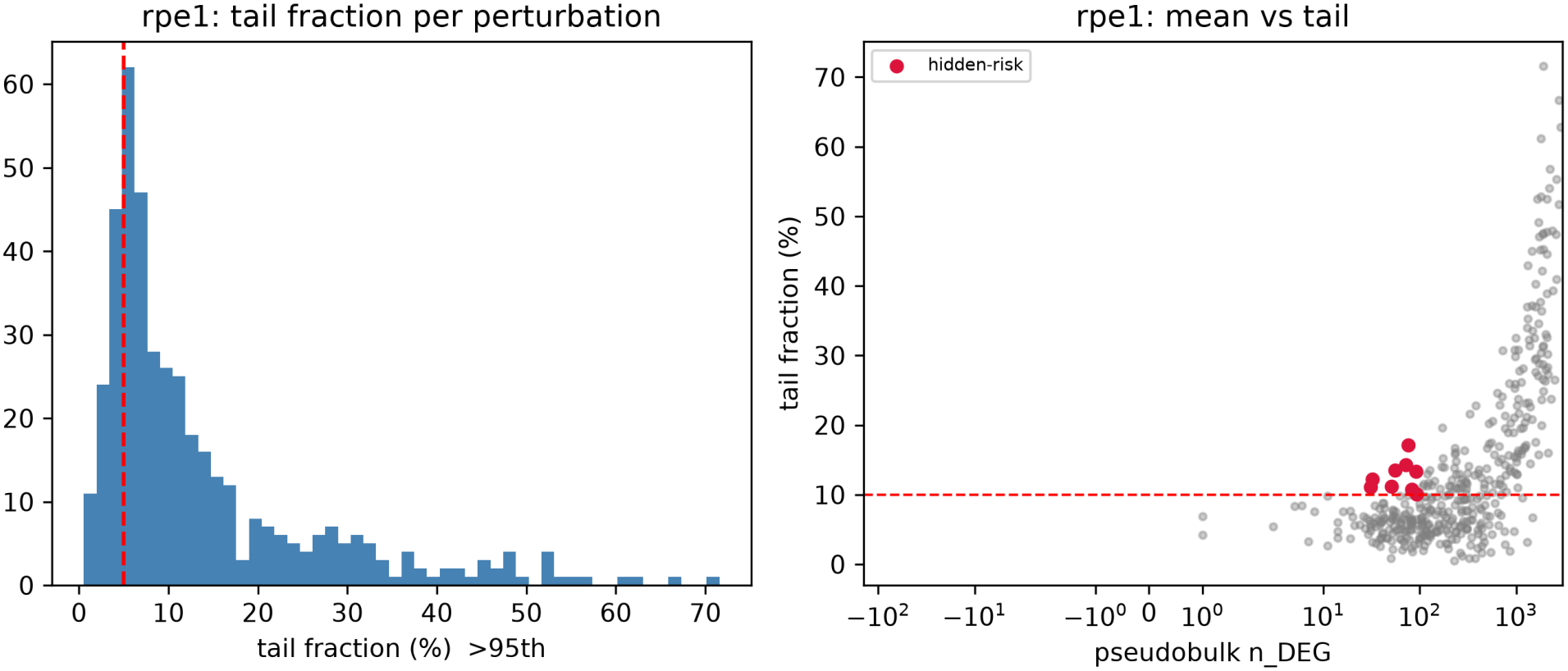
RPE1 replication;

**Fig. S3.**
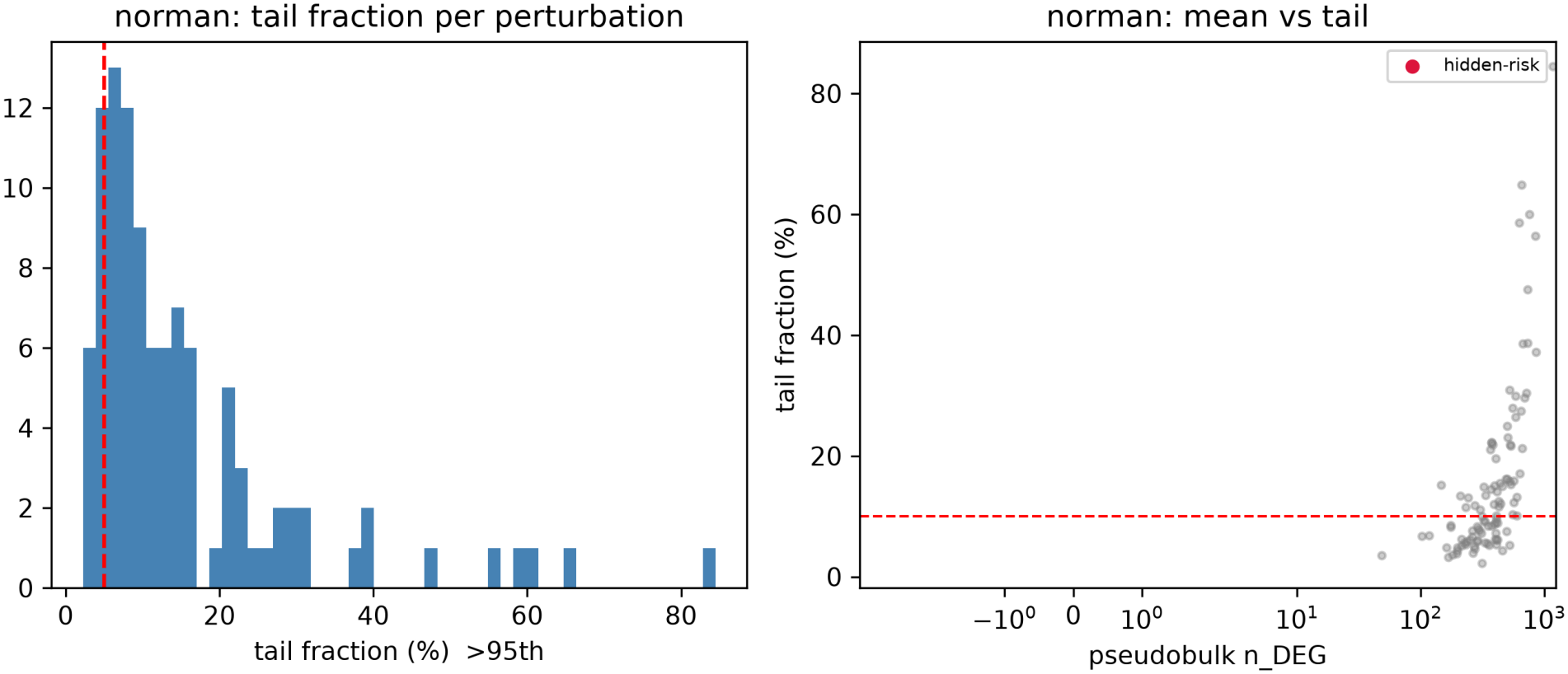
Norman 2019 (underpowered, reported transparently).

